# Comparative phylogeography reveals the evolutionary history of a gastrointestinal parasite and its main host

**DOI:** 10.64898/2026.12.20.775573

**Authors:** Abosede E. Olarewaju, Jarosław Bryk, Victoria I. Ayansola, Heikki Henttonen, Dawid Sadkowski, Alyssa Dunn, Anna Rybińska, Agnieszka Kloch

**Author notes:** Corresponding author details: Abosede E. Olarewaju, University of Warsaw, Institute of Ecology, Faculty of Biology, Warsaw, Poland.

## Abstract

Parasites often exhibit limited dispersal ranges depending on their host, especially host specific parasites with direct life cycles. After the last glacial maximum (LGM), hosts and their parasites’ spatial genetic structure have been affected by the post-glacial migratory pattern. The post-glacial recolonization pattern of many vertebrates has been well studied. However, the evolutionary histories of most gastrointestinal nematodes remain poorly understood. Here, we present a comparative population genomic and phylogeographic analysis of the parasitic nematode *Heligmosomum mixtum* and its primary host, the bank vole (*Myodes glareolus*). Using QuaddRAD sequencing, a restriction site-associated DNA sequencing approach, we analyzed 1,654 single-nucleotide polymorphisms (SNPs) of 109 *H. mixtum* and 12,346 SNPs of 290 *M. glareolus* sampled across Poland, the Czech Republic, and Finland. We compared the results with the mitochondrial cytB dataset. Our results revealed that *H. mixtum* populations exhibit stronger population structure, greater genetic differentiation, and lower genetic diversity than their hosts. We detected a distinct clustering of two sites in Northern Finland and greater mixing and gene flow across southern Finland and Central Europe in the parasites, which is also mirrored in the host. We detected significant co-phylogenetic signals in both datasets, providing evidence for a coupled evolutionary history. We further observed that bank vole populations from the Western lineage were infected with lower prevalence, with Czech populations being uninfected. To conclude, *H. mixtum* parasites have a concordant spatial genetic structure with their host, and it is driven uniquely and jointly by both geography and host genetic structure.

## Introduction

The demography and spatial genetic structure of many species in the Northern Hemisphere have been shaped by migration patterns after the last glacial maximum (LGM) (Hewitt 2000). The resulting genetic differences among populations has been widely discussed, but, given that experimental evidence involves only a handful of genes, little is known about their effect on variation on the genomic scale (Jones & Good, 2016). Post-glacial recolonisation patterns have mainly been inferred using mitochondrial DNA or a few nuclear loci, which capture only a small fraction of the genome and may provide an incomplete population history. The use of genome-wide sequencing has recently refined the understanding of post-glacial recolonisation in many vertebrates, revealing complex histories that were not inferred from a few markers (Marková et al., 2020; Kotlík et al., 2022). However, genomic studies remain scarce for invertebrates, particularly parasitic nematodes.

Parasitic nematodes are abundant, inhabiting diverse host taxa (Gilabert & Wasmuth, 2013; Bennett et al., 2022; Sajid et al., 2025). They are fast-evolving because of their short generation time and are important drivers of host-parasite coevolution (Filipiak et al., 2016). The spatial genetic structure of parasitic nematodes is shaped by environmental conditions, parasite life history, and host movement (Criscione et al., 2005; Huyse et al., 2005; Criscione, 2008). Because parasite dispersal and transmission are closely linked to host ecology and movement, parasite population genomics can reveal demographic history, movement patterns and local adaptation that are similar to or different from those observed in the hosts, thereby revealing new details on host evolutionary history and host-parasite coevolution (Criscione et al., 2005; Nieberding et al., 2005; Criscione, 2008).

Despite their ecological and evolutionary importance, wildlife parasitic nematodes remain underrepresented in population genomic studies. This is due to difficulty obtaining samples from the wild and challenges in obtaining high-quality DNA from tiny small-bodied parasites (Cole & Viney, 2018; Thorn et al., 2023). As a result, little is known about how post glacial colonisation history, host dispersal and local evolutionary processes have driven genome-wide diversity in natural parasite populations. Since parasite dispersal in species with direct life cycles is mostly dependent on host movement, their population genetic structure is predicted to be stronger than that of their hosts (Nieberding et al., 2005; reviewed by Cole & Viney, 2018). For example, phylogeography of *Heligmosomoides polygyrus* infecting the wood mouse (*Apodemus sylvaticus*) revealed parasite lineages that suggested the existence of a previously undetected host refugium (Nieberding et al., 2005). Nevertheless, host-parasite phylogeographic congruence is not universal. While concordance has been reported for some host-parasite systems (e.g. Osten-Sacken et al., 2017; Wasimuddin et al., 2016), incongruent phylogeographical structure has also been reported in bank vole and its nematode parasite *Heligmosomum mixtum* based on mitochondrial markers (Sakka et al., 2014).

As with other nematode parasites, the gastrointestinal parasite *H. mixtum* has received less attention compared to its main host, the Bank vole (*Myodes glareolus*). Bank vole postglacial recolonisation has been studied extensively, with seven distinct mtDNA lineages and a single lineage introgressed with *M. rustilus* established (Deffontaine et al., 2005; Abramson et al. 2009; Kotlík et al., 2006; Filipi et al., 2015; Kotlík et al., 2022; Colangelo et al., 2012; Wójcik et al., 2010; Tegelström 1987;). Genome-wide studies have shown that bank vole populations in Central Europe and Fennoscandia are characterized by high genetic diversity and admixture due to complex patterns of multiple colonization events (Marková et al., 2020; Kotlík et al., 2006). Although the *M. glareolus* is considered its primary host (Bugmyrin et al., 2005), *H. mixtum* has been reported to show weak host specificity (Sakka et al., 2014), with very low prevalence in other species of rodents (Grikienienė, 2005; Haukisalmi & Henttonen, 1993a; Mažeika et al., 2003; Kia et al., 2010; Zhigileva, 2011). *H. mixtum* are dioecious and sexually dimorphic, exhibiting a direct life cycle inhabiting the intestinal lumen of the duodenum of voles and mice across the Holarctic (Durette-Desset, 1985; Harris et al., 2015) and primarily feeds on gut content (Haukisalmi & Henttonen, 1993b). They reproduce sexually with three free-living larval stages. Infective L3 larvae develop in the environment and are transmitted via hosts’ ingestion of contaminated substrates (Bryant, 1973). These free-living stages are incapable of self-dispersal, and parasite gene flow is thus expected to mirror patterns of host movement and population connectivity (de Bellocq et al., 2003).

Reduced-representation sequencing approaches, e.g., restriction site-associated DNA sequencing (RADseq) have revolutionized lower-cost population genomic studies of non-model organisms including parasites by enabling the generation of thousands of genome-wide markers (Andrews et al., 2016; Hohenlohe et al., 2010). Although these methods have been widely applied to vertebrates, they have only recently begun to be used in parasitic nematodes, e.g., Horsehair worms (De Vivo et al., 2023), leaving major gaps in our understanding of parasite evolutionary history at the genome level (Cole et al., 2018; Thorn et al., 2023). The use of genome-wide markers for host-parasite phylogeography provides an opportunity to examine the extent of shared demographic histories between hosts and their parasites and the influence host histories have on parasites’ spatial genetic structure. In this study, we used genome-wide markers to investigate the population genomic structure and comparative phylogeography of the gastrointestinal helminth *Heligmosomum mixtum* and its main host, the bank vole, across Central and Northern Europe. We compared the population genetic structure of the host and parasite within the context of post-glacial recolonisation and determined the degree to which parasite population structure mirrors that of its host. We predicted that the population structure of the bank vole based on genome-wide markers generally reflect the pattern previously described using mtDNA (eg. Wójcik et al. 2010) but we anticipate that dense genome-wide markers will provide more detailed patterns of population mixing and greater spatial resolution (Markova et al. 2020). We further predicted that the *H. mixtum* population structure will be stronger compared to that of their hosts because its dispersal is largely limited by host movement, and we expect to detect more clades than in the host population. Finally, we predicted that parasite and host population structures would show significant phylogeographic congruence.

## Materials and methods

### Trapping and tissue sample collection of *M. glareolus*

Bank voles were sampled during field surveys in 2016, 2022, and 2023 (Figure 1; Table S1) along a north-south transect spanning different distances from known glacial refugia. Sampling targeted the Carpathian mitochondrial lineage in the Czech Republic and southern Poland and the Eastern lineage in central and northeastern Poland and Finland; Czech sites were also included to potentially capture the Western lineage. Voles were captured using wooden live traps arranged in transects, following established protocols (Behnke et al., 2001; Bajer et al., 2005; Behnke et al., 2008a, 2008b; Grzybek et al., 2015). Animals were weighed, sexed, and euthanised in accordance with Directive 2010/63/EU using isoflurane anaesthesia followed by cervical dislocation. Intestinal tracts were examined for *Heligmosomum mixtum* and other helminths following Kloch et al. (2010). Parasites were preserved in 70% ethanol, transported to the Wildlife Molecular Ecology Laboratory, University of Warsaw, and stored at −20°C until processing.

**Figure 1:**
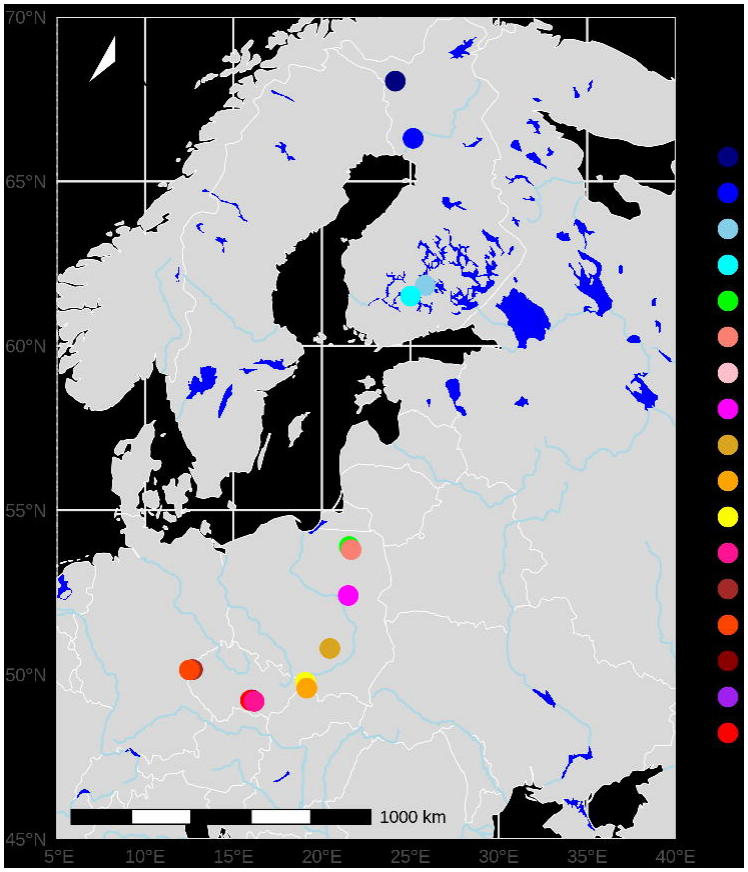
Map of sampling locations across Finland, Poland, and the Czech Republic. Point fill colours denote sampling localities. Population codes include a country suffix (_F, Finland; _P, Poland; _C, Czech Republic): PA_F (Pallasjärvi), PI_F (Pisavaara), LU_F (Luhanka), KU_F (Kuhmoinen), TA_P (Tatły), UR_P (Urwitałt), KU_P (Kury), GR_P (Grabow), CH_P (Kielce & Chęciny), PL_P (Płone & Kubisówka), RO_P (Roztoka & Wapienica), BR_C (Březník), SL_C (Slavkovský les), KA_C (Kačerov), ST_C (Studenec), SM_C (Smrk), and VL_C (Vladislav). Localities within 15 km with low sample sizes were later merged.

### DNA Extraction from *H. mixtum* and *M. glareolus*

Genomic DNA was extracted individually from *H. mixtum* nematodes preserved in 70% ethanol at - 20°C. Worms were thawed on ice, transferred to pre-chilled 1.5-ml low-bind tubes, and homogenised in 50 µl of Monarch® Genomic DNA Purification extraction buffer (New England Biolabs) using a micropestle for 30-60 s. An additional 550 µl of extraction buffer and 20 µl of proteinase K were added, and samples were incubated at 56°C for 1.5 h at 900 rpm. Following the addition of 10 µl RNase, samples were incubated for a further 30 min under the same conditions. After centrifugation at 2,500 × *g* for 3 min, the supernatant was transferred to a fresh tube. DNA was precipitated with 0.8 volumes of isopropanol on ice for 10 min and centrifuged at 16,000 × *g* for 20-30 min at 4°C. Pellets were washed twice with ice-cold 75% ethanol, centrifuged at 16,000 × *g* for 10 min at 4°C, and air-dried for 4 min. DNA was eluted in 35 µl of the elution buffer (New England Biolabs) at 37°C for 30 min at 300 rpm and stored at -20°C.

Genomic DNA from *M. glareolus* ear tissue was extracted using the Monarch® Genomic DNA Purification Kit (New England Biolabs), following the manufacturer’s tissue protocol. DNA concentrations were measured using the QuantiFluor® ONE dsDNA System and Quantus™ Fluorometer (Promega). Bank vole DNA integrity was assessed by 1% agarose gel electrophoresis using SimplySafe™ stain (EurX), and only high-molecular-weight DNA was used for library preparation.

### QuaddRADseq library preparation, raw read processing, mapping and SNP calling

QuaddRADseq library preparation and raw-read filtering for *M. glareolus* followed Olarewaju et al. (2026a). Loci were assembled de novo using Stacks v2.68 (Catchen et al., 2011, 2013), followed by reference alignment using the integrated approach described by Paris et al. (2017) and Rivera-Colón & Catchen (2021). Assembly parameters were optimized using the R80 method and the M = n, M - 1 = n and M + 1 = n criteria. Minimum stack depth (-m) was set to 3, while within-individual (-M) and among-individual (-n) mismatch parameters were evaluated from 1 to 9 using 25 individuals from 11 populations. Parameters were selected when the number of polymorphic loci shared by at least 80% of individuals plateaued, yielding final values of m = 3, M = 5 and n = 6. The resulting loci were aligned to the bank vole reference genome (Marková et al., 2023) using stacks-integrate-alignments with default settings. Individuals with mean sequencing depth below 3× were excluded, and SNPs were called using the Stacks populations module.

Bank vole SNPs were filtered using VCFtools v0.1.17 (Danecek et al., 2011) to retain biallelic loci with minor allele frequency (MAF) > 0.05, missingness < 10%, and read depth of 5 - 200. PLINK (Purcell et al., 2007; Chang et al., 2015) was used to prune loci in linkage disequilibrium (150bp window size, a 20 bp step, and a r² = 0.5) and filter loci based on Hardy-Weinberg equilibrium (p < 1×10). The final dataset comprised 12,234 SNPs from 290 individuals. To minimize potential biases associated with relatedness in ancestry estimation, pairwise kinship coefficients were calculated using KING (Manichaikul et al., 2010), and 54 individuals identified as second-degree relatives or closer (kinship coefficient > 0.125) were excluded.

For *H. mixtum*, library preparation and raw-read filtering followed Olarewaju et al. (2026a), except that variable amounts of DNA concentration were used and indexed Illumina adapters were added during 20-22 PCR cycles, depending on DNA concentration, using NEBNext Ultra II Q5 Master Mix. Quality-filtered reads were aligned to the *H. mixtum* reference genome (GCA_965643505.1) using BWA-MEM v0.7.8 (Li, 2013). SAM files were converted to sorted and indexed BAM files using SAMtools v0.1.18 (Li et al., 2009). The Stacks v2.68 `ref_map.pl` pipeline, including gstacks, was used for genotype calling and sequencing-depth assessment. Individuals with mean sequencing depth below 3× or missingness > 80% were excluded, and the pipeline was rerun before SNP calling with populations. VCFtools filtering retained biallelic loci with missingness < 20%, and minor allele count ≥ 2. PLINK was then used for linkage-disequilibrium pruning (150bp window size, a 20 bp step, and a r² = 0.5) and HardyWeinberg equilibrium (p > 1×10□□) filtering. The final dataset comprised 1,654 SNPs from 109 individuals.

### Cytochrome b amplification, library preparation and sequencing

Cytochrome *b* (cytb) was sequenced in a subset of samples to assign individuals to mitochondrial lineages, with 2-12 individuals selected per locality (Table S1). Species-specific primers were used to amplify cytb in *M. glareolus* (Kotlík et al., 2006) and *H. mixtum* (Sakka et al., 2014). Additional 25 previously sequenced *M. glareolus* individuals were included (Kloch & Biedrzycka, 2020), yielding 154 voles from 17 sites and 131 nematodes from 10 sites. Primer sequences and PCR conditions are provided in Table S2. PCR products were purified using the ProNex® Size-Selective Purification System (Promega) and libraries were prepared with NEBNext UltraExpress™ FS DNA Library Prep Kit (New England Biolabs), following the manufacturers’ protocols with modifications according to amplicon size and DNA concentration. Samples were indexed using NEBNext® Multiple Oligos for Illumina® (96 Unique Dual Index Primer Pairs), Set 1 (E6440), Set 2 (E6442), and Set 3 (E6444) (New England Biolabs, Ipswich, MA, USA) and sequenced as paired-end 150-bp reads at the Centre of New Technologies, University of Warsaw, Poland.

Reads were mapped using BWA-MEM version 0.7.18 (Li & Durbin, 2010) to the reference sequences for *M. glareolus* (DQ472258.1), and *H. mixtum* (HG966669). BAM files were merged and deduplicated with the Picard tool (http://broadinstitute.github.io/picard). Properly paired reads with mapping quality ≥ 20 were retained for variant calling with FreeBayes (Garrison & Marth, 2012). Variants were filtered with vcffilter v0.41, retaining sites with QUAL/AO > 10 and DP > 10. FASTA sequences were reconstructed from the filtered VCF files using vcfx (Castelli et al., 2015).

### Genome-wide population structure inferred from RADseq data

Population genetic analyses were conducted in R v4.3.3 (R Core Team, 2024). Observed and expected heterozygosity (H_o_) and (H_s_) and the inbreeding coefficient (F_is_) were calculated for each population using `basic.stat()` in hierfstat v 0.5-11 (Goudet, 2005). Hierarchical analysis of molecular variance (AMOVA) was performed using poppr v2.9.8 (Kamvar et al., 2014), with individuals grouped by country, region and population (Table S1). Variance components were tested using 999 permutations. Pairwise population differentiation F_ST_ (Wright’s F_ST_) was calculated using `stampFst()` in STAMPP v1.6.3 (Pembleton et al., 2013). Isolation by distance (IBD) was assessed separately for host and parasite populations using Mantel tests in vegan v2.7-3 (Oksanen et al., 2025), correlating pairwise genetic distances (Fst/1-Fst) with geographic distance (Km) using Pearson’s correlation coefficient and 999 permutations.

Population structure was investigated using discriminant analysis of principal components (DAPC) in adegenet (Jombart, 2008; Jombart et al. 2010; Jombart, & Ahmed, 2011). The number of genetic clusters was inferred using the `find.clusters()` function based on the Bayesian Information Criterion (BIC), and DAPC was performed using both inferred clusters and sampling localities as grouping factors. Individual ancestry coefficients were estimated using sparse non-negative matrix factorisation (snmf) in LEA (Frichot et al., 2014, 2015) evaluating K values ranging from 1 to 14. The optimal K was selected as the value for which the cross-entropy curve exhibits a plateau.

### Mitochondrial population structure inferred from cytochrome *b* sequences

To compare the findings with previous work on vole (Deffontaine et al., 2005; Filipi et al., 2015; Kotlík et al., 2006; Kotlík et al., 2022; Wójcik et al., 2010), a subset of the samples were assigned to their mtDNA lineage using neighbour-joining trees in MEGA 6 (Tamura et al. 2013). In the case of the bank voles, we included sequences from Kotlík et al. (2006) and Deffontaine et al. (2005) to ensure concordance with the known phylogeny of European bank voles. In the case of *H. mixtum*, we included sequences from Sakka et al. (2014). Next, host and parasite population structures were assessed using the DAPC adegenet package in R (Jombart, 2008; Jombart et al., 2010) estimating the optimal number of mitochondrial clusters with `find.clusters()` function based on BIC. The analyses were performed using inferred genetic clusters and sampling localities as grouping factors.

### Host-parasite genetic concordance, co-phylogeographic

Host-parasite genetic concordance was assessed using complementary distance-based approaches. Mantel and partial Mantel tests in vegan v2.7-3 (Oksanen et al., 2025) evaluated correlations between host and parasite genetic distance matrices, with partial Mantel tests controlling for geographic distance. Pearson’s correlation coefficients and 999 permutations were used to assess significance. Relationships between host and parasite genetic distances were visualised using linear regression. Distance-based Redundancy analysis (dbRDA) and variation partitioning were used to quantify the contributions of host genetic differentiation and geographic distance to parasite genetic differentiation. The unique contribution of each predictor conditioned on the other was also assessed, using 9999 permutations. Multicollinearity among explanatory variables was assessed using variance inflation factors (VIFs). Host PC1 and projected geography (latitude as Y) showed high VIFs (19.76 and 22.10, respectively), and strong correlation (r =-0.947). Despite this collinearity, both variables were retained because they represented different biological and spatial dimensions of parasite genetic differentiation. Their shared contribution was considered when interpreting the results.

### Co-phylogenetic analyses

Co-phylogenetic relationships were assessed using maximum-likelihood (ML) trees reconstructed independently for host and parasite cytb, and RADseq datasets, comprising 44 hosts and 67 parasites, and 77 hosts and 131 parasites, respectively. RADseq alignments were generated using the Stacks `--phylip-var-all` option as concatenated, non-partitioned datasets. The best-fitting nucleotide substitution models were selected using ModelFinder2 (Kalyaanamoorthy et al., 2017) in IQ-TREE v3.1.4 (Wong et al., 2026). Branch support was assessed using 1,000 ultrafast bootstrap and 1,000 SH-like approximate likelihood ratio test replicates (Guindon et al., 2010; Hoang et al., 2018), with the `-bnni` option applied to reduce potential overestimation of ultrafast bootstrap support. Selected models based on BIC were TPM3u+F+I+G4 and HKY+F+I for the cytb host and parasite datasets, respectively, and GTR+F+I+R8 and GTR+R4 for the corresponding RADseq datasets.

Global host-parasite phylogenetic congruence was evaluated using the Procrustean Approach to Cophylogeny (PACo; Balbuena et al., 2013) implemented in paco v0.4.0 (Hutchinson et al., 2017). Global fit significance was assessed using 999 permutations, with the Cailliez correction applied to non-Euclidean distances. Cophylogenetic tanglegrams were visualised using phytools v2.5-2 (Revell, 2024). The direction of gene flow among each of host and parasite populations was futher estimated using SNPs from the RADseq dataset used in population structure analysis in TreeMix v.1.13 (Pickrell & Pritchard, 2012). Six migration events at 10 iterations per each run for the host and parasite populations were conducted. After which the OptM package in R was used to determine the optimal migration edges using the ‘Evanno’ method (Fitak, 2021). And the tree with the highest log likelihood values were visualized.

## Results

### Comparison of the genetic diversity and differentiation of host and parasite populations

Overall genetic diversity, measured as observed heterozygosity, was higher in *M. glareolus* (Hs = 0.2435) than in *H. mixtum* (Hs = 0.0715) populations. Host populations exhibited a higher range of genetic diversity across the study area (Hs = 0.2138 - 0.2624) whereas parasite populations had lower ranges of genetic diversity (Hs = 0.0980 - 0.0638) (Table S3).

Population differentiation was higher in *H. mixtum* than in the host. The population differentiation (Fst) in the bank vole varies between 0.0091 - 0.2420 in the host and 0.09 - 0.3234 in *H. mixtum* populations. The lowest differentiation is between Studenec and Smrk both from the Czech republic (0.0091) in the host and Pallasjärvi and Pisavaara from the Finland (0.0933) in the parasites populations while the highest differentiation is between Kaceřov in Czech republic and Pisavaara in Finland (0.2420) in the host populations and Talty, Poland and Pallasjärvi, Finland in the parasites (0.3234) (Table S4)

Genetic structure was moderate in the host (ΦST = 0.167) but stronger in the parasite (ΦST = 0.2618) (Table 1). In *M. glareolus*, most genetic variation was found within individuals (83.27%), with the remaining 16.73% partitioned among hierarchical levels (between countries: 7.61%; between regions within countries: 2.59%; between populations within regions: 4.67%; among samples within populations: 1.84%). In contrast, *H. mixtum* exhibited a higher degree of differentiation, with 73.82% of variation within individuals and 26.18% distributed among populations (between countries: 6.66%; between regions within countries: 4.91%; between populations within regions: 3.58%, between samples within within population: 11.03%). All components were significant at 999 permutations except variation between regions within countries in *H. mixtum* (Table 1 and Table S5).

**Table 1.** Summarized hierarchical analysis of molecular variance (AMOVA) comparing genetic structure in the host *Myodes glareolus* and its parasite *Heligmosomum mixtum* using RAD-seq data.

|  | *M. glareolus* |  | *H. mixtum* |  |
| Source of variation | variance component | % | variance component | % |
|---|---|---|---|---|
| Among countries | 39.108 | 7.59 | 0.268 | 7.91 |
| Among regions within countries | 13.632 | 2.64 | 0.055 | 1.63 |
| Among populations within regions | 24.28 | 4.71 | 0.245 | 7.23 |
| Among individuals within populations | 9.209 | 1.79 | 0.434 | 12.83 |
| Within individuals | 429.29 | 83.27 | 2.381 | 70.39 |
| Total variance | 515.519 | 100 | 3.382 | 100 |
| Overall ΦST | 0.167 |  | 0.296 |  |

### Genetic differentiation and geographic distance

There was a strong, significant positive correlation between genetic distance (FST/(1 − FST)) and geographic distance (km) among host populations (r = 0.8794, P = 0.001; Figure 2A), with geographic distance explaining 77.33% of the observed genetic differentiation. In *H. mixtum*, pairwise genetic distance was significantly correlated with geographic distance (r = 0.7529, P = 0.001; Figure 2B) and 56.69% explained by geography.

**Figure 2.**
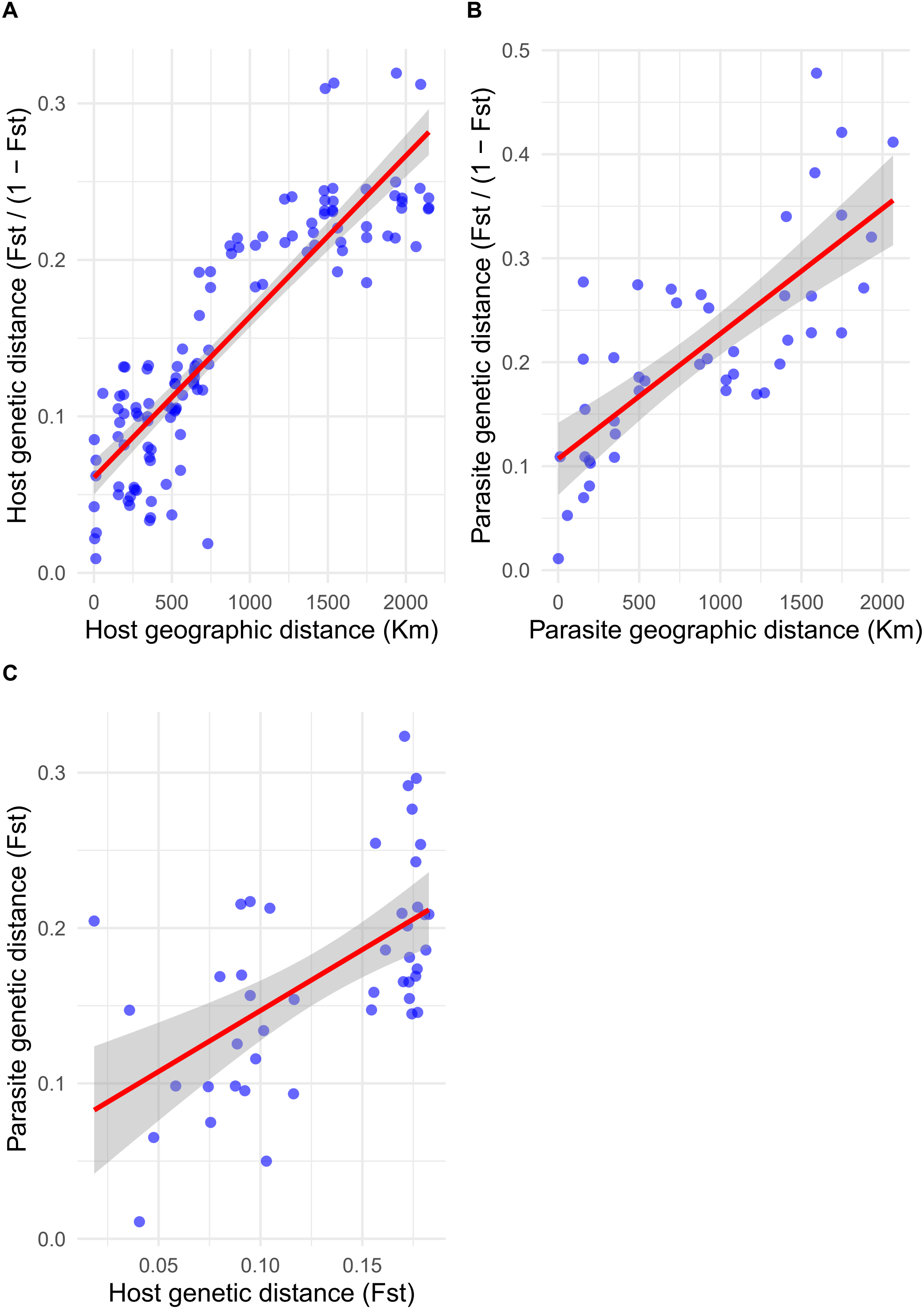
Relationships between pairwise genetic (FST/(1 − FST)) and geographic distances (km) among host and parasite populations. (A) Correlation between pairwise genetic differentiation and geographic distance among *M. glareolus* populations. (B) Correlation between pairwise genetic differentiation and geographic distance among *H. mixtum* populations. (C) Relationship between pairwise genetic differentiation in *M. glareolus* and *H. mixtum* across all shared sampling locations. Each point represents a pairwise comparison between populations.

### Population genetic structure and admixture analysis of the host and parasite populations

Both host and parasite populations revealed strong genetic structure. For the host populations the number of clusters without a prior group defined was five (Figure 3A), revealing a strong genetic clustering according to sampling localities (Figure 3B). Cluster 1 comprises sites from southern Poland (Beskid Żywiecki) and the Czech Republic (Slavkovský les, Křižanovská vrchovina) (Figure 3B), despite the presences of Sudetes mountain between them and exhibiting considerably difference in parasite loads. Cluster 2 consisted of two sites in north eastern Poland (Mazury), whereas cluster 3 included three sites from central Poland (Góry Świętokrzyskie and Mazowsze), the fourth and fifth clusters comprised populations from Finland. (Figure 3B).

**Figure 3.**
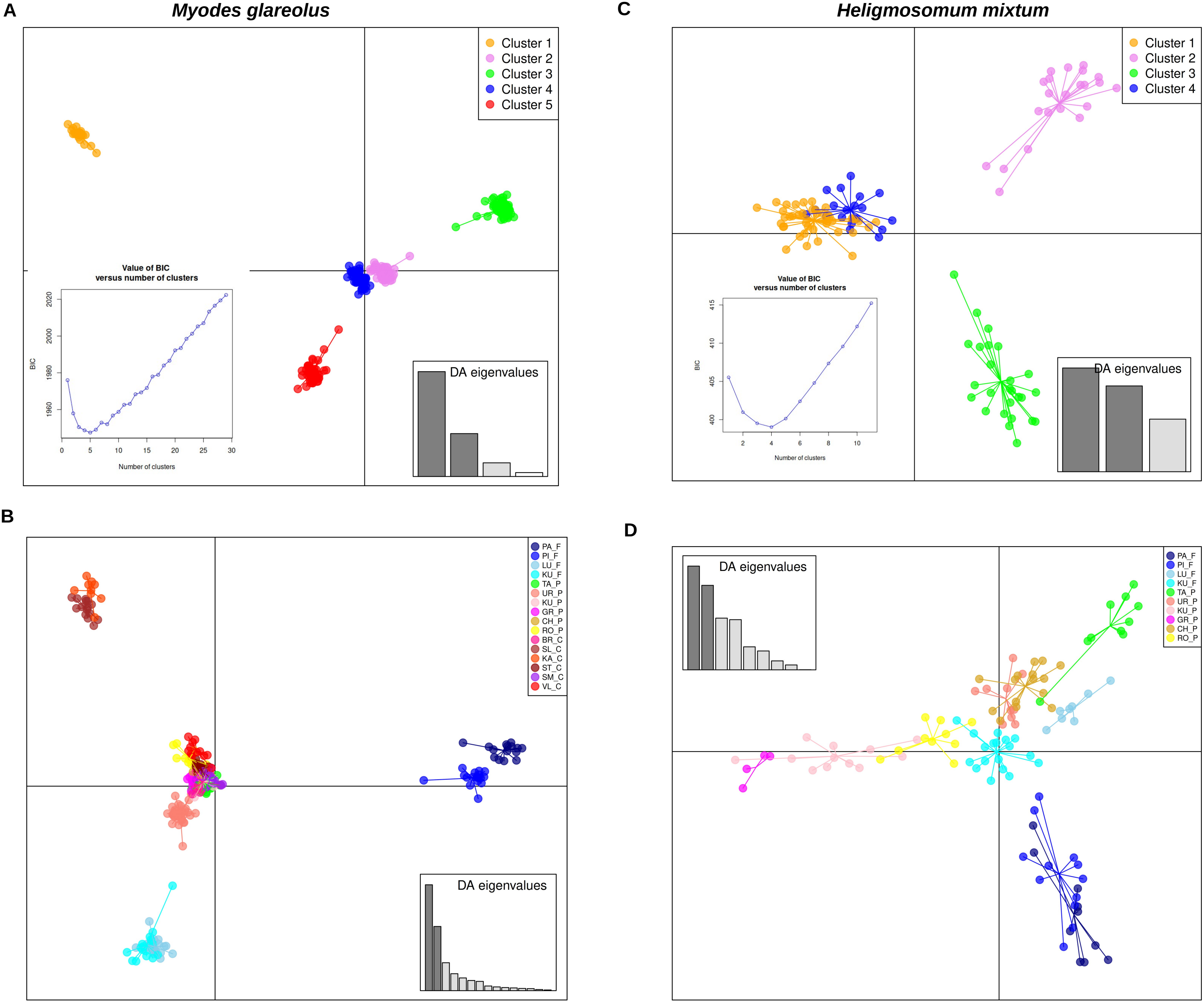
Discriminant analysis of principal components (DAPC) showing population genetic structure in the parasite *H. mixtum* and its host *Myodes glareolus*. (A) Scatterplot of the first two discriminant functions for *M. glareolus*, revealing five genetic clusters (K = 5) inferred from the BIC. Each point represents an individual and is coloured according to inferred cluster membership. (B) DAPC of *M. glareolus* individuals grouped by sampling locality, with points coloured by population of origin. Clear population structuring is observed, with most localities forming distinct clusters, although some overlap is visible. (C) Scatterplot of the first two discriminant functions for *H. mixtum*, revealing four genetic clusters (K = 4) inferred from the Bayesian Information Criterion (BIC). Each point represents an individual and is coloured according to inferred cluster membership. (D) DAPC of *H. mixtum* individuals grouped by sampling locality, with points coloured by population of origin. Locality abbreviations are provided in Figure 1 & Table S1.

The parasite populations were grouped to four genetic clusters (Figure 3C). Most individuals from the Góry Świętokrzyskie and Beskid Żywiecki regions, together with a subset of samples from the Mazury region. The remaining Mazury individuals were primarily grouped into cluster 1, whereas Finnish samples were predominantly assigned to clusters 4 and 3 (Figure 3C).

Figure 4 shows the admixture results for *H. mixtum* and *M. glareolus* populations across values of K=4 - 8. For *M. glareolus* populations, the number of ancestral components was difficult to resolve when all samples were included in the analysis. However, after removing 54 closely related individuals, the ancestry structure became clearer, with seven distinct ancestral components identified.

**Figure 4:**
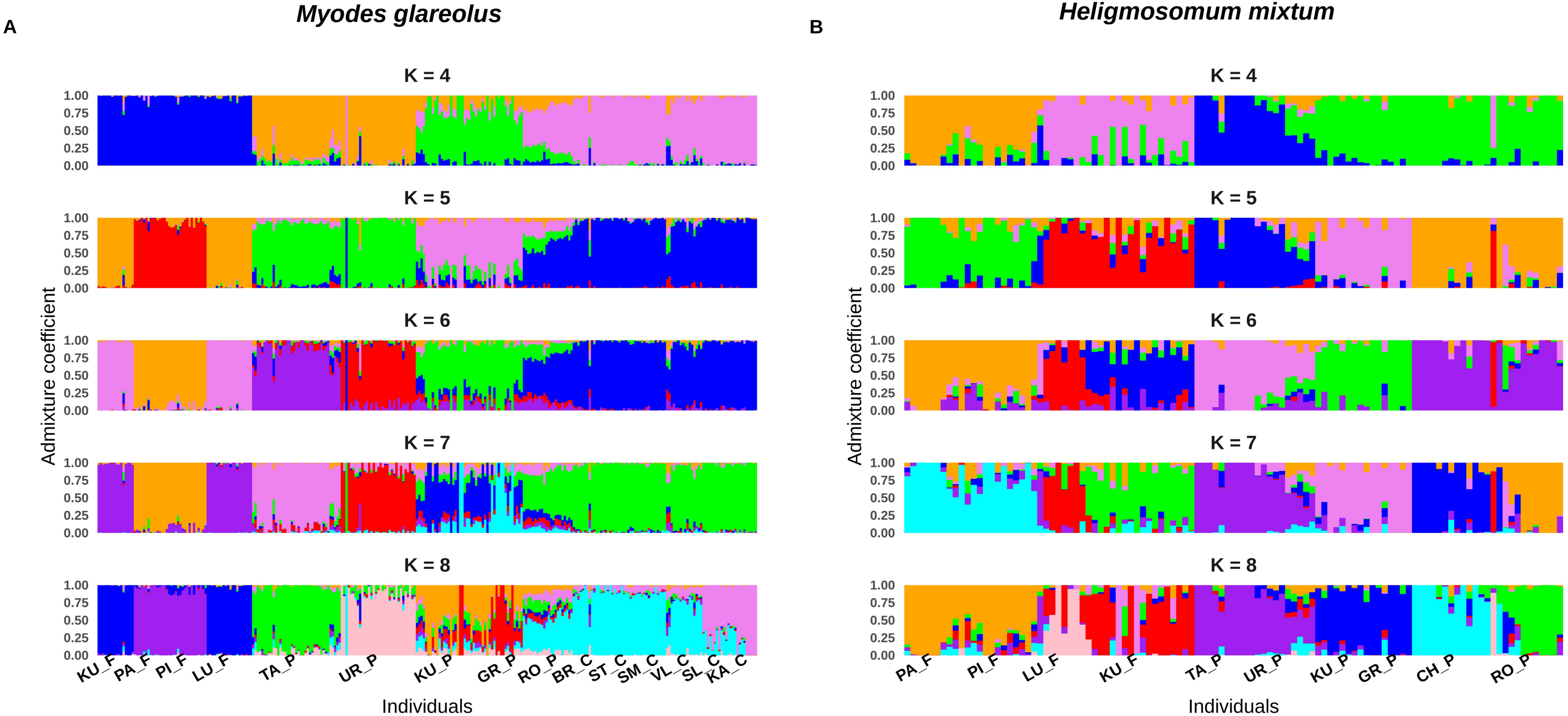
Admixture plots for *Myodes glareolus* (A) and its parasite *Heligmosomum mixtum* (B) across K = 4 to K = 8. Each vertical bar represents an individual, and each colour corresponds to a single inferred genetic cluster. Plots illustrate how cluster assignment patterns change across different values of K for both parasite and host populations.

Consistent with the DAPC analysis, the ADMIXTURE analysis revealed strong geographic structuring in *M. glareolus*. At K = 5, individuals were assigned to five major ancestral components. Finnish bank voles were almost assigned to two ancestry components (orange and red). Populations from the Mazury region (Talty and Urwitałt) predominantly shared another ancestry component, whereas individuals from central Poland (Góry Świętokrzyskie and Mazowsze) formed a third ancestry group, with some admixture from individuals from Beskid Żywiecki and Slavkovský les, Křižanovská vrchovina regions in Czech republic which forms the fourth ancestry component. At K = 6, the bank vole from the Mazury regions further differentiated into distinct ancestral components even though they are geographically closse (< 20km).

In *H. mixtum* populations, the ADMIXTURE analysis also revealed strong geographic structuring. At K = 4, individuals were assigned to four major ancestral components. Finnish bank voles were separated into two different ancestral components (orange and purple). Populations from the Mazury region (Talty and Urwitałt) predominantly shared another ancestry component with gene flow from individuals from central Poland (Góry Świętokrzyskie and Mazowsze). The last cluster comparises of populations from Beskid Żywiecki in Poland.

### Co-phylogeographic association between host and parasite populations

Mantel test comparing pairwise genetic differentiation between bank vole and *H. mixtum* populations revealed a significant moderate positive correlation (r = 0.5822, P = 0.004; Figure 2C). However, after controlling for geographic distance, the association became negatively correlated and not statistically significant (r =-0.1101, P = 0.775). These results suggest that the observed host-parasite genetic congruence in phylogeographic structure is driven by shared geography. Additionally, dbRDA revealed a significant association between *H. mixtum* genetic differentiation, host genetic differentiation, and geography. The model explained 63.33% of the total variation in parasite genetic differentiation (adjusted R² = 0.633, P = 0.001) (Table S6). Variation partitioning showed that 22.2% of the variation was attributed to host genetic differentiation whereas geography accounted for 25.0% and 16.1% of the variation was shared between host genetic differentiation and geography. (Figure S1).

### Phylogenetic relationships and population structure based on mitochondrial cytochrome b

Cytochrome B sequence analysis on 157 *M. galreolus* individuals identified 65 haplotypes. The Neighbor-joining tree (Figure S2) grouped the individuals to 4 mitochondrial lineages (Carpathian, Eastern, Western and Ural), which generally confirms with many previous studies (Deffontaine et al., 2005; Filipi et al., 2015; Kotlík et al., 2006; Kloch & Biedrzycka, 2020). On the Neighbor-joining tree, Pisavaara and Pallasjärvi are visibly distrinct, also DAPC shows most of the populations overlap except for these populations (Figure S3). They are most similar to Ural mtDNA lineages, and may be introgressed with *M. rutilus*. The distinct grouping of the Pisavaara and Pallasjärvi was also observed in the parasites.

Cytochrome B sequence analysis of 131 *H. mixtum* individuals revealed 53 haplotypes. The neighbor-joining tree (Figure S4) approximately grouped the individuals into 6 groups, although some groups were not well defined and were poorly resolved. Overall, sequence similarity showed some correspondence with geographic location. PC1 clearly differentiated samples from northern Finland from the rest. It also showed a distinction of samples from southern Poland from the rest that formed a single cluster. (Figure S3).

### Co-phylogenetic association between hosts and their parasites

Significant co-phylogenetic signal was detected between the host and parasite phylogeny using sequences from both 43 host and 69 parasites, and 77 host and 131 parasites generated from the cytb (*m^2^xy* = 0.1087, *P* < 0.001, n= 1000) and RADseq dataset (*m^2^xy* = 0.0003, *P* < 0.001, n= 1000) respectively. This shows that the parasite phylogeny tracks the host phylogeny and that they have both undergone coupled evolutionary change.

Visual inspection of the tanglegram (Figure 5 and Figure 6) revealed partial topological concordance between host and parasite phylogeny. The host phylogenetic tree based on cytb clearly grouped individuals into clades corresponding to the mtDNA lineages previously described. Individuals from northern Finland (Pallasjärvi and Pisavaara) were all classified as Ural lineage. Southern Finland and North Eastern Poland voles were assigned to the Eastern mtDNA lineage, and South-Central and Southern Poland (Beskidy) belong to the Carpathian lineage. Whereas the parasite cytb tree generally did not reflect the phylogenetic pattern of the host nor geographic divisions. For instance, some parasites from southern Finland (Lu and Ku) and south-central Poland grouped together while separate although less well defined clades were formed with individivuals from south and central Poland. In some cases, parasites from the same host (eg. KZ09 or CH19) did not belong to the phylogenetic group. Clear concordance was visible only in the case of the samples from northern Finland in a separate clade formed in both host and parasite within their respective trees (Figure 5).

**Figure 5.**
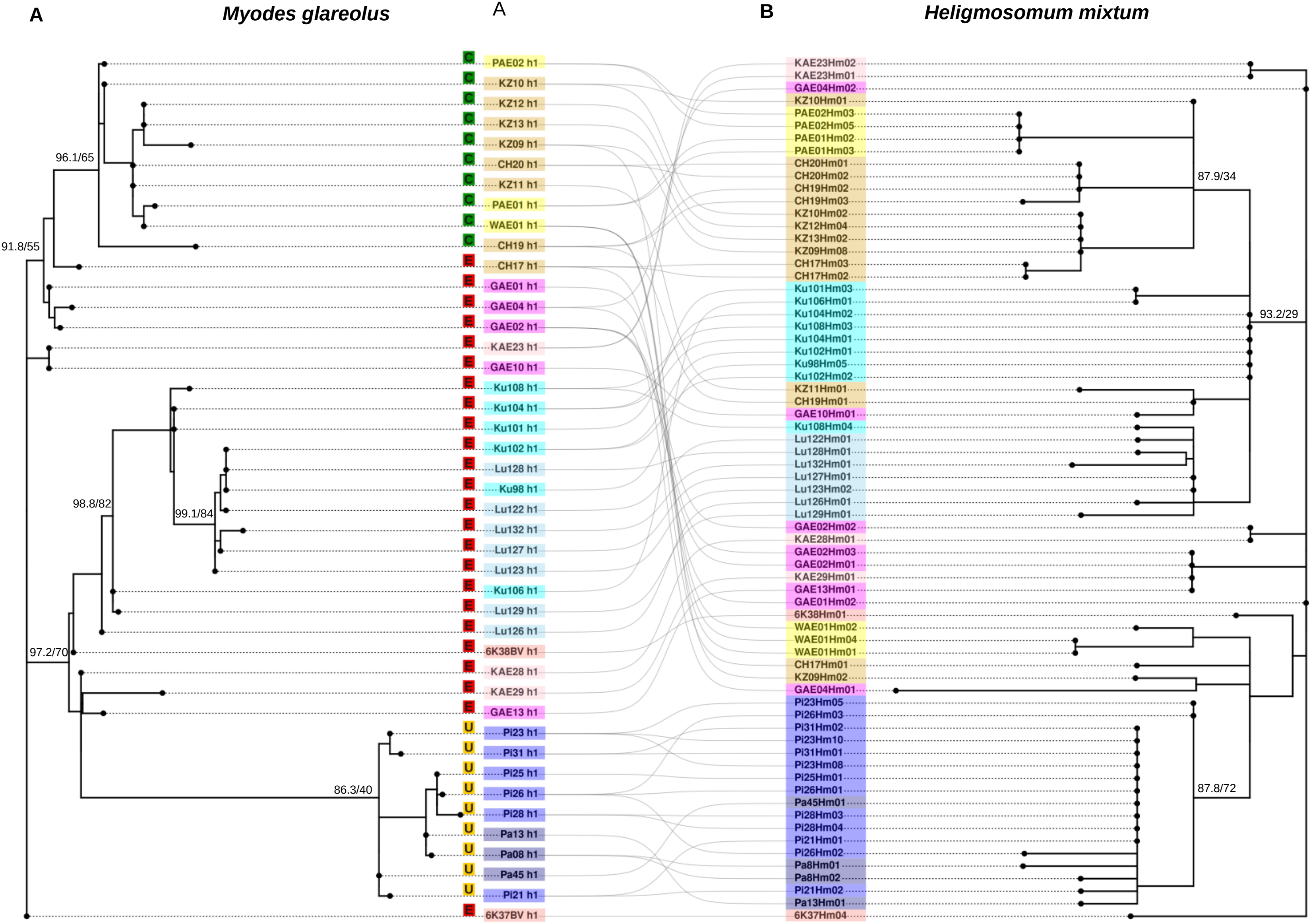
Tanglegram showing the maximum-likelihood phylogenetic trees based on mitochondrial cytochrome *b* sequences of 43 *Myodes glareolus* hosts (1,074 bp; left) (A) and 69 *Heligmosomum mixtum* nematode parasites (493 bp; right) (B). Letters on the host tree branches indicate the host mitochondrial DNA lineages (C = Carpathian, E = Eastern, U = Ural), coloured according to previously published classifications. Individual host and parasite tips are coloured according to their respective sampling localities. Connecting lines indicate associations between individual hosts and their parasites; some hosts are associated with multiple parasites.

**Figure 6.**
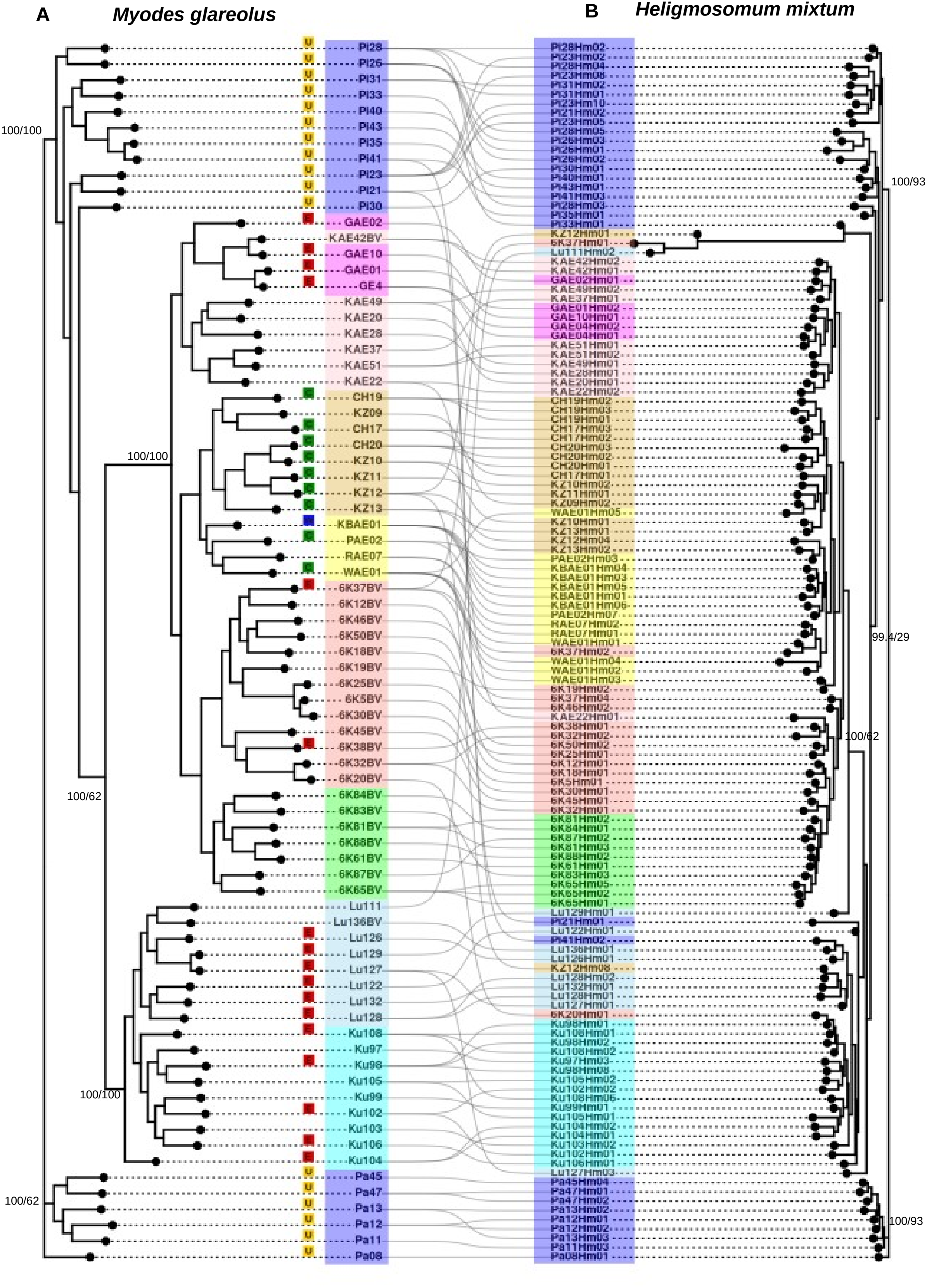
Tanglegram showing the maximum-likelihood phylogenetic trees based on RAD-seq dataset of 77 *Myodes glareolus* hosts (left) (A) and 131 *Heligmosomum mixtum* nematode parasites (right) (B). Letters on the host tree branches indicate the host mitochondrial DNA lineages (C = Carpathian, E = Eastern, W = Western U = Ural), coloured according to previously published classifications. Some hosts are without the letters because they were not assigned to their mtDNA lineage. Individual host and parasite tips are coloured according to their respective sampling localities. Connecting lines indicate associations between individual hosts and their parasites; some hosts are associated with multiple parasites.

RadSeq host phylogeny has a similar topology as based on cytochrome b, as shown in Figure 6. Samples from northern Finland (Pallasjärvi) form a separate clade. Voles from southern Finland (Luhanka and Kuhmoinen) form a distinct clade together with a sister group including all other samples from Poland and Czech Republic. Unlike the cytochrome b based topology, the RadSeq data for the nematode revealed that the parasite grouped into clades generally resembling the host phylogeny. There are however several notable exceptions eg. Parasites KZ12 and 6K20 from hosts captured in central-south (Kielce) and northern Poland (Urwialt) are located within a clade comprising nematodes from south Finland.

In the host, TreeMix analysis revealed 4 migration events, one is between Luhanka (Lu_F) and Vladislav (VL_C), another is from Mazury region (TA_P and UR_P) to Beskid Żywiecki (RO_P) and Křižanovská vrchovina regions (SM_C, ST_C, BR_C & VL_C) and from these populations to Kiecle (CH_P). The Fourth migration event from Kacerov (KA_C) in Slavkovský les to populations in Křižanovská vrchovina (SM_C, ST_C, BR_C & VL_C) both in Czechia (Figure S5A). And in the parasite, 3 migration events were identified. One from, Mazury region (TA_P and UR_P) to Luhanka (Lu_F), another Kiecle (CH_P) to Kury (KU_P) in Poland and the last migration from Kuhmoinen (Ku_F) in Finland to Grabow (GR_P) in Poland (Figure S5B).

## Discussion

Population genomics and phylogeograpic studies in parasitic nematodes of wild animal species have received less attention as compared to vertebrate host species (Cole & Viney, 2018; Gilabert & Wasmuth, 2013; Thorn et al., 2023). Few available studies on population genetics are mainly carried out using mitochondrial markers such as COI and CytB, ribosomal markers such as ITS, or microsatellites (Nieberding et al., 2004, 2005, 2008; Sakka et al., 2014; Wasimuddin et al., 2016; Umhang et al., 2021; Králová-Hromadová et al., 2025; Edila et al., 2026) but are limited in the level of resolution provided for studying population structure, demographic history, and patterns of host-parasite phylogeography compared to what can be achieved using genome-wide genetic markers.

In this study, we combined population structure determined using both cytochrome B with genome-wide data to study the population genetic structure and host-parasite phylogeography of *H. mixtum* and its main host, the bank vole, across a broad geographic range. This allowed us to first assign *M. glareolus* individuals to mitochondrial lineages previously described (Deffontaine et al., 2005; Filipi et al., 2015; Kotlík et al., 2006) and compared with its gastrointestinal parasite. We proceeded to use SNPs data to investigate whether the spatial genetic structure of the parasite mirrors that of its host and to assess the extent to which host history (genetic structure) and geography may contribute to parasite population differentiation. Our result shows two main patterns. First, parasite populations are more genetically differentiated with lower diversity than host populations. Second, although parasite ctyb tree topography does not completely overlap with the host phylogeny, *H. mixtum* and *M. glareolus* exhibited significant concordance in spatial genetic structure, with host genetic differenciation and geography explaining significant distinct and overlapping fractions of the variation in parasite genetic differenciation. This suggests that the shared spatial and demographic history contributes to parasite phylogeography, rather than parasite differentiation being solely driven by host genetic structure. There are however notable exceptions, and few nematode individuals did not match the phylogenetic position of their hosts. Nonetheless, the phylogeography of *H. mixtum* seems to partly mirror that of its host, while the greater differentiation and reduced diversity of parasite populations suggest that other processes specific to the parasite influences its population structure.

The genome-wide data provided greater resolution of population structure than mitochondrial CytB in *H. mixtum*. This difference is consistent with the expectation that multilocus nuclear markers can detect population subdivision that may remain unresolved using a single locus. For example, De Vivo et al. (2023) used COXI and ddRADseq to provide information about population structure and demographic history of Taiwanese horsehair worms and also recommended the use of multiple loci in parasite conservation genetics. Mitochondrial and nuclear markers sometimes reflect different components of population history because of differences in inheritance mode, effective population size, recombination, sex-specific dispersal, introgression and genetic drift (Toews & Brelsford, 2012)

### Stronger population differentiation in the parasite than in the host

Stronger population differentiation and lower within-population genetic diversity observed in *H. mixtum* compared with *M. glareolus* is consistent with the theory that gene flow in parasites can be more restricted than in the host especially for parasites with narrower host specificity (Martinu et al., 2018; Nadler, 1995). Most studies up to date reported that parasite structure was stronger than those of hosts (reviewed by Cole & Viney 2018) because migration abilities of parasites with direct life cycle and no intermediate host are practically limited to the migration of their hosts (Nieberding et al., 2005). Also, a successful gene flow in the parasite population requires establishment and persistence in the new host population after dispersal by the host (Wells, & Flynn, 2022). As a result, parasite gene flow is often more restricted than that of their hosts, resulting in stronger genetic subdivision among populations and reduced genetic diversity (Blouin et al., 1995; Criscione & Blouin, 2004; Archie & Ezenwa, 2011). For parasites that depend on host movement for transmission, other aspects of parasite biology, environment conditions can also jointly shape their population genetics (Cole & Viney, 2018; Wassimuddin et al., 2016). McCoy (2009) similarly suggested that host demography and parasite biology can influence parasite metapopulation dynamics through local extinction and recolonization, making genetic drift an important factor influencing parasite diversity.

Although *H. mixtum* has been reported from several rodent species, these do not necessarily indicate that the parasite is a true host generalist. The bank vole is widely recognised as its main host, while infections in other rodent species may reflect opportunistic transmission, spillover events, or accidental infections, particularly in areas where bank vole densities are low or where the main host is temporarily absent. Other hosts may not contribute equally to parasite transmission or gene flow, since parasites are largely maintained by single host species and contribute most to long-term parasite persistence (Fenton et al., 2015) and possible coevolution between the host and parasite. Therefore, *H. mixtum* has a strong evolutionary association with *M. glareolus* despite occasional ocurrence in other rodent hosts. The parasite movement may be more limited than host dispersal, which could contribute to the stronger genetic differentiation observed among parasite populations. This is consistent with previous studies showing that parasite life history and transmission routes can influence genetic differentiation among populations (Criscione & Blouin, 2004; Barrett et al., 2008). Our results suggest that host dispersal alone does not fully explain patterns of parasite population connectivity.

### Host-parasite congruence and the role of host population history and geography

Despite the stronger population differentiation observed in *H. mixtum*, we found significant concordance between host and parasite genetic structure in both types of dataset. This suggests that parasite population structure is couped with the genetic structure of their host and that *M. glareolus* population history and spatial distribution may provide an important context for understanding the distribution of genetic variation in *H. mixtum*. However, the concordance between host and parasite genetic structure may be mainly due to parasite dispersal being linked to host movement, as well as their shared geographic and demographic history. Other studies have also highlighted the role of shared history and geography in shaping the congruence in host and parasite genetic structure (Park et al., 2020; Hay et al., 2018; du Toit et al. 2013). Similar congruence has also been reported in other mammal-helminth systems in which parasites rely heavily on a single host species for transmission, resulting in parallel evolutionary histories. For example, Osten-Sacken et al. (2017) found that the population genetic structure of the intestinal nematode *Baylisascaris procyonis* largely followed that of its raccoon host. Similar patterns have been reported in pairwise genetic distances between the primates (*Alouatta palliata*) and their pinworms (*Trypanoxyuris*) but not in their phylogenies (Solórzano-García et al., 2021). Together, these findings suggest that host dispersal and demographic history are major drivers of the population structure of *H. mixtum*, despite its occasional occurrence in alternative rodent hosts. Apart from the importance of shared history, our results also highlight that geography is important to the understanding of parasite phylogeography (Nieberding et al 2008; Lei et al., 2024).

Early morphological studies suggested that heligmosomid nematodes and their microtine hosts may have undergone parallel evolution (Durette-Desset, 1967; Asakawa, 1988). However, recent molecular studies have shown that the evolutionary history of these parasites and their hosts is more complex, with host switching and geographical processes also contributing to their diversification (Nieberding et al., 2004, 2008; Zaleśny et al., 2015; Alnaqeb et al., 2022). For example, Sakka et al. (2014) reported low genetic divergence and weak mitochondrial phylogeographic structure in *H. mixtum*, with incorgruent phylogeographic patterns in *M. glareolus*. Although the weak phylogeographical structure is consistent with our mitochondrial analysis, we detected significant co-phylogenetic signals between the host and parasite in both types of datasets. This difference may be due to higher resolution of genome-wide SNP data, which capture variation across many nuclear loci rather than a single mitochondrial marker which provides greater resolution for detecting population structure and historical demographic processes (Markova et al., 2020), allowing host-parasite evolutionary relationships to be inferred with greater confidence. Recent whole-genome studies of the parasitic nematode *Strongyloides rattis* have demonstrated that genome-wide data reveal complex population genetics of the nematodes that cannot be detected using a single mitochondrial locus (Cole et al., 2023). Also, the consistency of the co-phylogenetic signals across the two datasets suggests that the evolutionary histories of *H. mixtum* and *M. glareolus* evolutionarily couped. These findings provide evidence of long-term evolutionary association between the two species, consistent with the broader hypothesis of host-associated diversification proposed for heligmosomid nematodes and microtine rodents.

Additionally, our results are consistent with the complex population history of bank vole emerging from genome-wide studies. Recent work has shown that the genetic structure of *M. glareolus* in Europe reflects contributions from multiple glacial refugia and subsequent admixture, patterns that are not always evident from only studying mitochondrial data (Marková et al., 2020; Horníková et al., 2021). Importantly, *H. mixtum* prevalence in Bank vole Western lineage (Czech republic and southern populations) was low compared to other lineages. Olarewaju et al., (2026b) also reported that *H. mixtum* prevalence reduced towards Western Europe and this pattern does not appear to be driven by sampling effort, latitude, or climatic variables suggesting that other ecological or historical processes may influence the observed distribution. Therefore the complex host migratory pattern might have influenced the low prevalence observed in these lineages and towards the western populations of the host range.

## Acknowledgements

We appreciate the support of Joelle Gouy de Bellocq and Alena Fornůsková from Czech Academy of Sciences, Institute of Vertebrate Biology for their help during data collection in the Czech Republic, Jarosław Bryk for access to the Orion computer cluster during AEO research visit at University of Huddersfield, Anna Karnkowska from University of Warsaw for access to the server at the Institute of Evolutionary Biology, Aleksandra Biedrzycka and Joanna Kołodziejczyk, for help with the use of the Pippin Prep machine at the Institute of Nature Conservation, Polish Academy of Sciences. Also we appreciate Manuela Kieninger and Lewis Stevens for teaching the Mordified Picogram input multimodal sequencing (PiMmS) protocol during AEO research visit to the Blaxter faculty at Wellcome Sanger Institute.

## Data Accessibility and Benefit-Sharing section

### Data Accessibility Statement

The host and parasite ddRADseq data generated and analysed in this study are available in the National Center for Biotechnology Information (NCBI) Sequence Read Archive (SRA) under BioProject accessions PRJNA1465137 (link) and PRJNA1547333 (link), respectively. The mitochondrial cytochrome *b* (*cytb*) sequences generated for the host and parasite are deposited in the NCBI Nucleotide database under accession numbers (SUB16182617) and (SUB16392006), respectively. The filtered SNP datasets, scripts, and associated metadata supporting the findings of this study are publicly available in Zenodo (Olarewaju et al., 2026c; link). The metadata include sampling coordinates (decimal degrees), collection dates (day/month/year), and corresponding NCBI BioSample accession numbers that link the host and parasite samples to their respective ddRADseq and *cytb* sequence data.

## Benefit-Sharing Statement

A research collaboration was developed with a scientist from a country that provided genetic samples, the collaborator has been included as co-author. For other countries local scientists were consulted during sampling collection, their contributions have been described in acknowledgements. All data have been shared with the broader public via appropriate biological databases as described above.

## Author’s contributions

A.E.O., Methodology, Data collection, Investigation, Data analysis, Funding Acquisition, Writing - Original Draft, Manuscript review and editing; J.B., Methodology, Data analysis, Manuscript review and editing; V.I.A., Data collection, Manuscript review and editing; H.H., Data collection, D.S., laboratory work; A.D., Data collection, A.R., Data collection; A.K., Conceptualisation, Methodology, Data collection, Data analysis, Funding Acquisition, Writing-Original Draft, Manuscript review and editing, Supervision. All authors gave final approval for publication.

## Financial Support

This study was funded by grant 2020/39/O/NZ8/01596 from the National Science Centre (NCN) to AK, grant BPN/PRE/2022/1/00025/U/00001 from the National Agency for Academic Exchange (NAWA), BOB-IDUB-622-479/2023 and BOB-IDUB-622-548/2025 micro-grant under Action IV.4.1 “A complex programme of support for UW PhD students” implemented in the program “Excellence Initiative – Research University” to AEO.

## Competing interests

The authors declare there are no conflicts of interest.

## Ethical standards

All procedures involving animals were reviewed and approved by the National Ethical Committee for Research on Animals under Resolution No. 12/2022. Fieldwork was conducted in state-owned forests, and no specific permits or licences were required for sampling.

---

**Table S1. Summary of sampling and genomic dataset filtering for *Myodes glareolus* and *Heligmosomum mixtum* across study populations.** The table summarises, for each sampling location, the number of *M. glareolus* individuals trapped. It also summarizes the number of host and parasite individuals genotyped for the CytB gene and the RADseq dataset, as well as the final number of samples retained after genomic quality filtering (e.g., N290 = 290 individuals; N127 = 127 individuals) for downstream analyses.

**Table S2. Primers and PCR conditions used to amplify studied loci in both species.** PCR reaction mixture was made in a 15μl volume of 7.5μl of One Taq Hot Start 2X Master mix with standard Buffer (New England Biolabs), 0.3μl of 10μM each of forward and reverse primers, 1μl and 1.5μl of template DNA for M. glareolus and H. mixtum respectively and nuclease-Free water was added to make up the total. The cycling conditions were initial denaturation at 94°C for 30secs, followed by 35 cycles of denaturation at 94°C for 30secs, 30secs at melting temperature (Tm) specific for each pair of primers and annealing time (ta) specific for each gene at 68°C, extended at 68°C for 5 minutes and a final extension of 5 mins at 68°C and held at 4°C.

**Table S3. Population-level estimates of genetic diversity for *Myodes glareolus* and its nematode parasite *Heligmosomum mixtum***

**Table S4. Combined pairwise Fst values among samples localities of the host populations and the parasite populations.** Values above the diagonal represent genetic differentiation among bank vole populations, while values below the diagonal represent genetic differentiation among *H. mixtum* populations. Diagonal elements and localities without parasites are without values.

**Table S5. Hierarchical analysis of molecular variance (AMOVA) for Myodes glareolus and Heligmosomum mixtum populations.**

**Table S6. Results of distance based redundancy analysis (dbRDA) assessing the combined and unique effect of host genetic differenciation and geographic on parasite genetic differenciation.** Statistical significance was assessed using 9999 permutations.

**Figure S1. Venn diagram of variation partitioning results based showing the combined and unique contributions of the two explanatory variables.**

**Figure S2. *Myodes glareolus* phylogeny based on cytochrome B.** The tree also included samples from Deffontaine et al. (2005), Kotlík et al. (2006) and Kloch & Biedrzycka, (2020)

**Figure S3. Discriminant analysis of principal components (DAPC) showing population genetic structure in the parasite *H. mixtum* and its host *M. glareolus* based on cytochrome B** (A) DAPC of *M. glareolus* individuals grouped by sampling locality (B) DAPC of *H. mixtum* individuals grouped by sampling locality. Points are coloured by population of origin. Locality abbreviations include a country suffix (_F, Finland; _P, Poland; _C, Czech Republic): PA_F (Pallasjärvi), PI_F (Pisavaara), LU_F (Luhanka), KU_F (Kuhmoinen), TA_P (Tatły), UR_P (Urwitałt), KU_P (Kury), GR_P (Grabow), CH_P (Kielce & Chęciny), PL_P (Płone & Kubisówka), RO_P (Roztoka & Wapienica), BR_C (Březník), SL_C (Slavkovský les), KA_C (Kačerov), ST_C (Studenec), SM_C (Smrk), and VL_C (Vladislav).

**Figure S4. *Heligmosomum mixtum* phylogeny based on cytochrome B.** The tree also included samples from Sakka et al. (2014).

**Figure S5. TreeMix plots for *Myodes glareolus* (A) and *Heligmosomum mixtum* (B) populations.** The arrow is colored according to migration weight and indicates the direction of gene flow. Population codes include a country suffix (_F, Finland; _P, Poland; _C, Czech Republic): PA_F (Pallasjärvi), PI_F (Pisavaara), LU_F (Luhanka), KU_F (Kuhmoinen), TA_P (Tatły), UR_P (Urwitałt), KU_P (Kury), GR_P (Grabow), CH_P (Kielce & Chęciny), PL_P (Płone & Kubisówka), RO_P (Roztoka & Wapienica), BR_C (Březník), SL_C (Slavkovský les), KA_C (Kačerov), ST_C (Studenec), SM_C (Smrk), and VL_C (Vladislav).

## Notes

https://doi.org/10.5281/zenodo.24834390

### Competing Interest Statement

The authors have declared no competing interest.

