## Supplementary material for "Comparative phylogeography reveals the evolutionary history of a gastrointestinal parasite and its main host": Table S1

**Table S1. Summary of sampling and genomic dataset filtering for *Myodes glareolus* and *Heligmosomum mixtum* across study populations.** The table summarises, for each sampling location, the number of *M. glareolus* individuals trapped. It also summarizes the number of host and parasite individuals genotyped for the CytB gene and the RADseq dataset, as well as the final number of samples retained after genomic quality filtering (e.g., N290 = 290 individuals; N109 = 109 individuals) for downstream analyses.

| Country | Region | Region | Population_ID | Locality | Trapping Year | latitude | longtitude | Bank voles Trapped | *M. glareolus* | | | | *H. mixtum* | | | |
|---|---|---|---|---|---|---|---|---|---|---|---|---|---|---|---|---|
| | | | | | | | | | **CtyB gene** | | **Rad-seq** | | **CtyB gene** | | **Rad-seq** | |
| | | | | | | | | | **n genotyped** | **n after filtering** | **n genotyped** | **n after filtering** | **n genotyped** | **n after filtering** | **n genotyped** | **n after filtering** |
| | | | | | | | | | | | | **N290** | | **N131** | | **N109** |
| Finland | Northern Finland | Lapland | PA_F | Pallasjärv | 2022 | 68.05 | 24.15 | 74 | 11 | 11 | 16 | 15 | 26 | 7 | 22 | 10 |
| Finland | North-West Finland | Lapland | PI_F | Pisavaara | 2022 | 66.30944 | 25.15694 | 27 | 8 | 8 | 16 | 17 | 16 | 15 | 22 | 12 |
| Finland | Central Finland | Keski-Suomi | LU_F | Luhanka | 2022 | 61.83667 | 25.84444 | 36 | 9 | 9 | 21 | 20 | 19 | 14 | 24 | 8 |
| Finland | Western Finland | Pirkanmaa | KU_F | Kuhmoinen | 2022 | 61.51083 | 25.01167 | 16 | 7 | 5 | 16 | 16 | 20 | 14 | 32 | 18 |
| Poland | Northeast Poland | Mazury | TA_P | Tatły | 2016 | 53.89467 | 21.55137 | 39 | 3 | 3 | 39 | 39 | 15 | 15 | 27 | 9 |
| Poland | Northeast Poland | Mazury | UR_P | Urwitałt | 2016 | 53.79858 | 21.65472 | 52 | 2 | 2 | 35 | 33 | 14 | 14 | 26 | 11 |
| Poland | Central Poland | Mazowsze | KU_P | Kury | 2022 | 52.40904 | 21.51146 | 54 | 12 | 12 | 34 | 33 | 15 | 15 | 23 | 12 |
| Poland | Central Poland | Mazowsze | GR_P | Grabow | 2022 | 52.40611 | 21.48811 | 16 | 8 | 8 | 14 | 14 | 8 | 8 | 8 | 4 |
| Poland | Central South Poland | Góry Świętokrzyskie | CH_P | Kielce & Chęciny | 2023 | 50.80235 | 20.450316 | 9 | 9 | 9 | 9 | 9 | 20 | 17 | 26 | 15 |
| Poland | South Poland | Beskid Żywiecki | PL_P | Plone & KuBisowka | 2022 | 49.588285 | 19.14568 | 4 | 4 | 3 | 4 | 4 | 10 | 7 | 14 | 7 |
| Poland | South Poland | Beskid Żywiecki | RO_P | Roztoka&Wapienica | 2023 | 49.768075 | 19.076075 | 9 | 7 | 5 | 9 | 9 | 8 | 5 | 7 | 3 |
| Czech | North Czech | Křižanovská vrchovina | BR_C | Březník | 2023 | 50.82485 | 20.45137 | 22 | 10 | 10 | 17 | 17 | 0 | 0 | 0 | 0 |
| Czech | South Czech | Slavkovský les | SL_C | Slavkovsky les | 2022 | 50.15237 | 12.696495 | 17 | 11 | 8 | 15 | 15 | 0 | 0 | 0 | 0 |
| Czech | South Czech | Slavkovský les | KA_C | Kacerov | 2022 | 50.14168 | 12.51081 | 21 | 11 | 11 | 9 | 9 | 0 | 0 | 0 | 0 |
| Czech | North Czech | Křižanovská vrchovina | ST_C | Studenec | 2023 | 49.18579 | 16.17448 | 14 | 7 | 7 | 13 | 13 | 0 | 0 | 0 | 0 |
| Czech | North Czech | Křižanovská vrchovina | SM_C | Smrk | 2023 | 49.23219 | 16.02366 | 18 | 9 | 9 | 15 | 15 | 0 | 0 | 0 | 0 |
| Czech | North Czech | Křižanovská vrchovina | VL_C | Vladislav | 2023 | 49.21579 | 15.96171 | 13 | 7 | 7 | 12 | 12 | 0 | 0 | 0 | 0 |
| | | | | | | | **Total** | **441** | **135** | **127** | **294** | | **171** | **131** | **231** | **109** |

Due to the low population density, voles were captured at several sites within 15 km radius. PL_P and RO_P samples were merged to become Beskid
