## Supplementary material for "Comparative phylogeography reveals the evolutionary history of a gastrointestinal parasite and its main host": Table S2

**Table S2. Primers and PCR conditions used to amplify studied loci in both species.** PCR reaction mixture was made in a 15μl volume of 7.5μl of One Taq Hot Start 2X Master mix with standard Buffer (New England Biolabs), 0.3μl of 10μM each of forward and reverse primers, 1μl and 1.5μl of template DNA for M. glareolus and H. mixtum respectively and nuclease-Free water was added to make up the total. The cycling conditions were initial denaturation at 94°C for 30secs, followed by 35 cycles of denaturation at 94°C for 30secs, 30secs at melting temperature (Tm) specific for each pair of primers and annealing time (ta) specific for each gene at 68°C, extended at 68°C for 5 minutes and a final extension of 5 mins at 68°C and held at 4°C

| **Cytochrome b locus** | **primers 5'→3'** | **source** | **Tm** | **ta** |
| --- | --- | --- | --- | --- |
| *M. glareolus* | F: CCCTCTAATCAAAATCATCAA<br>R: TTTCATTTCTGGTTTACAAGAC | Kotlik et al. (2006) | 50 | 60s |
| *H. mixtum* | 3F: CTGCTGATGGYTCAATAGCTT<br>3R: GGGTCACCCAACCTAAAAGG | Sakka et al. (2014) | 50 | 60s |
