## Supplementary material for "Comparative phylogeography reveals the evolutionary history of a gastrointestinal parasite and its main host": Table S3

**Table S3. Population-level estimates of genetic diversity for *Myodes glareolus* and its nematode parasite *Heligmosomum mixtum***

| locality | population_ID | *M. glarolus* | | | *H. mixtum* | | |
| --- | --- | --- | --- | --- | --- | --- | --- |
| | | **Ho** | **Hs** | **Fis** | **Ho** | **Hs** | **Fis** |
| Březník | BR_C | 0.2544 | 0.2592 | 0.0188 | - | - | - |
| Kielce & Chęciny | CH_P | 0.2544 | 0.2604 | 0.0164 | 0.0673 | 0.0847 | 0.1693 |
| Grabow | GR_P | 0.2625 | 0.2498 | -0.0386 | 0.0767 | 0.0794 | -0.0012 |
| Kacerov | KA_C | 0.2396 | 0.2338 | -0.0231 | - | - | - |
| Kuhmoinen | KU_F | 0.2145 | 0.2169 | 0.0091 | 0.0790 | 0.0875 | 0.1007 |
| Kury | KU_P | 0.2563 | 0.2571 | 0.0042 | 0.0665 | 0.0795 | 0.1465 |
| Luhanka | LU_F | 0.2192 | 0.2196 | 0.0013 | 0.0963 | 0.0980 | 0.0360 |
| Pallasjärv | PA_F | 0.2142 | 0.2223 | 0.0344 | 0.0721 | 0.0706 | -0.0201 |
| Pisavaara | PI_F | 0.2209 | 0.2192 | -0.0070 | 0.0657 | 0.0846 | 0.1772 |
| Beskid | RO_P | 0.2548 | 0.2641 | 0.0286 | 0.0650 | 0.0689 | 0.0531 |
| Slavkovsky les | SL_C | 0.2506 | 0.2566 | 0.0204 | - | - | - |
| Smrk | SM_C | 0.2482 | 0.2620 | 0.0433 | - | - | - |
| Studenec | ST_C | 0.2594 | 0.2633 | 0.0107 | - | - | - |
| Tatły | TA_P | 0.2460 | 0.2506 | 0.0158 | 0.0654 | 0.0638 | -0.0074 |
| Urwitałt | UR_P | 0.2487 | 0.2515 | 0.0149 | 0.0605 | 0.0682 | 0.0861 |
| Vladislav | VL_C | 0.2526 | 0.2589 | 0.0159 | - | - | - |
