## Supplementary material for "Comparative phylogeography reveals the evolutionary history of a gastrointestinal parasite and its main host": Table S4

**Table S4. Combined pairwise Fst values among samples localities of the host populations and the parasite populations.** Values above the diagonal represent genetic differentiation among bank vole populations, while values below the diagonal represent genetic differentiation among *H. mixtum* populations. Diagonal elements and localities without parasites are without values.

| | ***M. glareolus* Fst Values** | | | | | | | | | | | | | | | | |
|---|---|---|---|---|---|---|---|---|---|---|---|---|---|---|---|---|---|
| ***H. mixtum* Fst values** | | **PA_F** | **PI_F** | **LU_F** | **KU_F** | **TA_P** | **UR_P** | **KU_P** | **GR_P** | **CH_P** | **RO_P** | **BR_C** | **ST_C** | **SM_C** | **VL_C** | **SL_C** | **KA_C** |
| | **PA_F** | | 0.0357 | 0.1165 | 0.1162 | 0.1786 | 0.1827 | 0.1614 | 0.1806 | 0.1812 | 0.1771 | 0.1969 | 0.1917 | 0.1890 | 0.1932 | 0.1999 | 0.2420 |
| | **PI_F** | 0.0933 | | 0.1029 | 0.1046 | 0.1722 | 0.1762 | 0.1557 | 0.1769 | 0.1772 | 0.1732 | 0.1938 | 0.1880 | 0.1875 | 0.1919 | 0.1972 | 0.2384 |
| | **LU_F** | 0.2128 | 0.1471 | | 0.0184 | 0.1695 | 0.1729 | 0.1545 | 0.1731 | 0.1743 | 0.1701 | 0.1928 | 0.1879 | 0.1866 | 0.1923 | 0.1963 | 0.2364 |
| | **KU_F** | 0.2045 | 0.1540 | 0.0500 | | 0.1707 | 0.1744 | 0.1565 | 0.1765 | 0.1763 | 0.1725 | 0.1942 | 0.1891 | 0.1887 | 0.1932 | 0.1972 | 0.2379 |
| | **TA_P** | 0.3234 | 0.2538 | 0.2014 | 0.2095 | | 0.0584 | 0.0801 | 0.0950 | 0.0907 | 0.0904 | 0.1152 | 0.1087 | 0.1076 | 0.1108 | 0.1177 | 0.1542 |
| | **UR_P** | 0.2765 | 0.2088 | 0.1690 | 0.1653 | 0.0983 | | 0.0877 | 0.1016 | 0.0976 | 0.0950 | 0.1170 | 0.1146 | 0.1134 | 0.1168 | 0.1246 | 0.1614 |
| | **KU_P** | 0.2546 | 0.1859 | 0.1586 | 0.1473 | 0.1687 | 0.0983 | | 0.0406 | 0.0756 | 0.0744 | 0.1023 | 0.0937 | 0.0945 | 0.0953 | 0.1049 | 0.1413 |
| | **GR_P** | 0.2963 | 0.2086 | 0.1737 | 0.1546 | 0.2170 | 0.1340 | 0.0110 | | 0.0923 | 0.0886 | 0.1164 | 0.1080 | 0.1078 | 0.1108 | 0.1180 | 0.1611 |
| | **CH_P** | 0.2426 | 0.1858 | 0.1457 | 0.1448 | 0.1697 | 0.1158 | 0.0749 | 0.0953 | | 0.0476 | 0.0785 | 0.0689 | 0.0670 | 0.0730 | 0.0812 | 0.1252 |
| | **RO_P** | 0.2916 | 0.2135 | 0.1811 | 0.1654 | 0.2154 | 0.1566 | 0.0979 | 0.1254 | 0.0652 | | 0.0521 | 0.0439 | 0.0414 | 0.0465 | 0.0536 | 0.0963 |
| | **BR_C** | No *H. mixtum* parasites from these populations | | | | | | | | | | | 0.0324 | 0.0341 | 0.0437 | 0.0615 | 0.1020 |
| | **ST_C** | | | | | | | | | | | | | 0.0091 | 0.0250 | 0.0501 | 0.0909 |
| | **SM_C** | | | | | | | | | | | | | | 0.0214 | 0.0505 | 0.0927 |
| | **VL_C** | | | | | | | | | | | | | | | 0.0518 | 0.0956 |
| | **SL_C** | | | | | | | | | | | | | | | | 0.0672 |
| | **KA_C** | | | | | | | | | | | | | | | | |
