## Supplementary material for "Comparative phylogeography reveals the evolutionary history of a gastrointestinal parasite and its main host": Table S5

**Table S5. Hierarchical analysis of molecular variance (AMOVA) for *Myodes glareolus* and *Heligmosomum mixtum* populations.**

| | Source of variation | df | Sum of squares | Mean square | Variance component | % variation | Φ-statistic | P |
|---|---|---|---|---|---|---|---|---|
| | Among countries | 2 | 19,298.50 | 9,649.25 | 39.108 | 7.59 | 0.076 | 0.004 |
| | Among regions within countries | 6 | 12,127.37 | 2,021.23 | 13.632 | 2.64 | 0.029 | 0.025 |
| | Among populations within regions | 7 | 9,253.33 | 1,321.90 | 24.28 | 4.71 | 0.052 | 0.001 |
| | Among individuals within populations | 274 | 122,672.13 | 447.71 | 9.209 | 1.79 | 0.021 | 0.026 |
| ***M. glareolus*** | Within individuals | 290 | 124,494.04 | 429.29 | 429.29 | 83.27 | | 0.001 |
| | **Total** | 579 | 287,845.37 | 497.14 | 515.519 | 100 | 0.167 | 0.001 |
| | Among countries | 1 | 66.1 | 66.1 | 0.268 | 6.66 | 0.0666 | 0.001 |
| | Among regions within countries | 5 | 100.49 | 20.1 | 0.055 | 4.9 | 0.0526 | 0.001 |
| | Among populations within regions | 3 | 29.69 | 9.9 | 0.245 | 3.58 | 0.04 | 0.001 |
| | Among individuals within populations | 99 | 586.81 | 5.93 | 0.434 | 11.03 | 0.13 | 0.001 |
| ***H. mixtum*** | Within individuals | 109 | 497.39 | 4.56 | 2.381 | 73.82 | | 0.008 |
| | **Total** | 217 | 1280 | 5.9 | 3.382 | 100 | 0.2618 | 0.001 |
