## Supplementary material for "Comparative phylogeography reveals the evolutionary history of a gastrointestinal parasite and its main host": Table S6

**Table S6. Results of distance based redundancy analysis (dbRDA) partitioning host and geographic effects on parasite genetic differenciation. Statistical significance was assessed using 9999 permutations. Partial RDA models estimate the unique contribution of each explanatory variable after accounting for the other.**

| Model | Explanatory variable(s) | Conditional variable | df | Model | Adjusted $R^2$ | F | P-value |
|---|---|---|---|---|---|---|---|
| Model_1 | 3 host PCs + geography | – | 4 | Full model | 0.633 | 4.106 | 0.001 |
| Model_2 | 3 host PCs alone | – | 2 | Host alone | 0.383 | 2.863 | 0.006 |
| Model_3 | geography alone | – | 2 | Geography alone | 0.411 | 4.145 | 0.001 |
| Model_4 | 3 host PCs | Geography | 2 | Host \| Geography | 0.222 | 2.41 | 0.009 |
| Model_5 | geography | Host | 2 | Geography \| Host | 0.25 | 3.044 | 0.005 |
