## Supplementary figures and images for "Comparative phylogeography reveals the evolutionary history of a gastrointestinal parasite and its main host"

### Figure S1

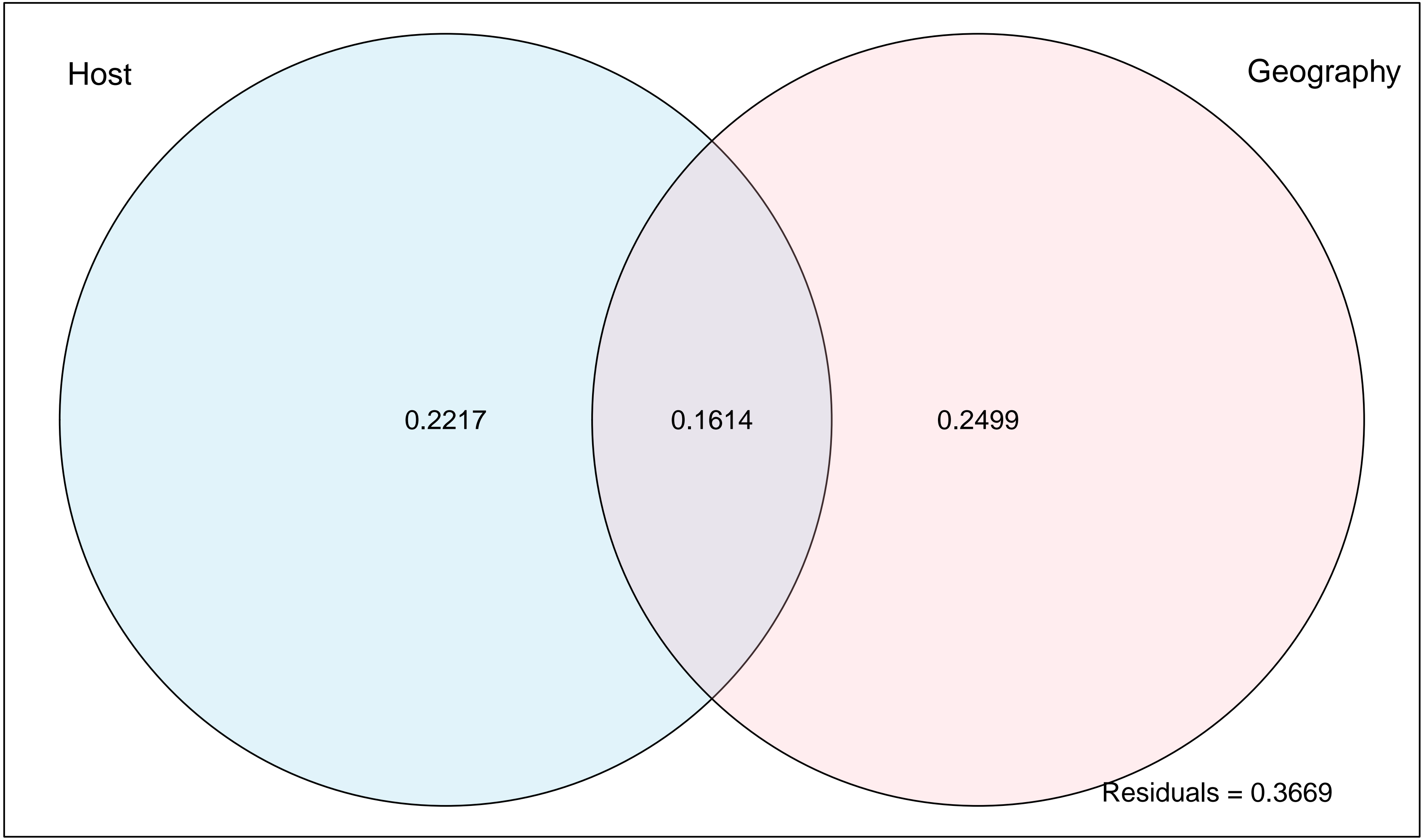

Host
Geography
0.2217
0.1614
0.2499
Residuals = 0.3669

### Figure S2

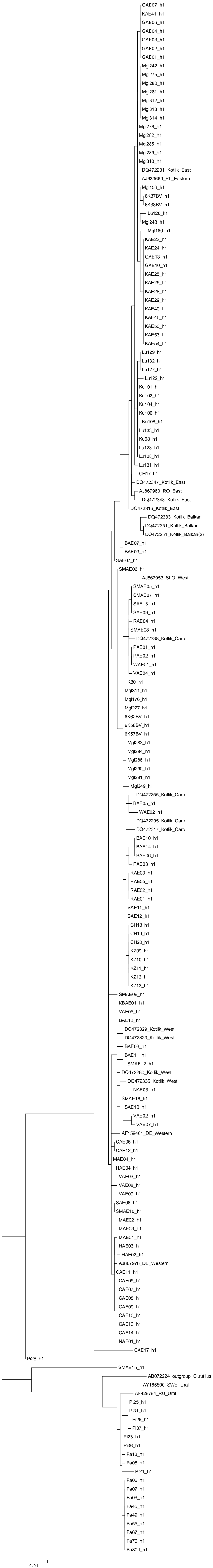

GAE07_h1
KAE41_h1
GAE06_h1
GAE04_h1
GAE03_h1
GAE02_h1
GAE01_h1
Mgl242_h1
Mgl275_h1
Mgl280_h1
Mgl281_h1
Mgl312_h1
Mgl313_h1
Mgl314_h1
Mgl278_h1
Mgl282_h1
Mgl285_h1
Mgl289_h1
Mgl310_h1
DQ472231_Kotlik_East
AJ639669_PL_Eastern
Mgl156_h1
6K37BV_h1
6K38BV_h1
Lu126_h1
Mgl248_h1
Mgl160_h1
KAE23_h1
KAE24_h1
GAE13_h1
GAE10_h1
KAE25_h1
KAE26_h1
KAE28_h1
KAE29_h1
KAE40_h1
KAE46_h1
KAE50_h1
KAE53_h1
KAE54_h1
Lu129_h1
Lu132_h1
Lu127_h1
Lu122_h1
Ku101_h1
Ku102_h1
Ku104_h1
Ku106_h1
Ku108_h1
Lu133_h1
Ku98_h1
Lu123_h1
Lu128_h1
Lu131_h1
CH17_h1
DQ472347_Kotlik_East
AJ867963_RO_East
DQ472348_Kotlik_East
DQ472316_Kotlik_East
DQ472233_Kotlik_Balkan
DQ472251_Kotlik_Balkan
DQ472251_Kotlik_Balkan(2)
BAE07_h1
BAE09_h1
SAE07_h1
SMAE06_h1
AJ867953_SLO_West
SMAE05_h1
SMAE07_h1
SAE13_h1
SAE09_h1
RAE04_h1
SMAE08_h1
DQ472338_Kotlik_Carp
PAE01_h1
PAE02_h1
WAE01_h1
VAE04_h1
K80_h1
Mgl311_h1
Mgl176_h1
Mgl277_h1
6K62BV_h1
6K58BV_h1
6K57BV_h1
Mgl283_h1
Mgl284_h1
Mgl286_h1
Mgl290_h1
Mgl291_h1
Mgl249_h1
DQ472255_Kotlik_Carp
BAE05_h1
WAE02_h1
DQ472295_Kotlik_Carp
DQ472317_Kotlik_Carp
BAE10_h1
BAE14_h1
BAE06_h1
PAE03_h1
RAE03_h1
RAE05_h1
RAE02_h1
RAE01_h1
SAE11_h1
SAE12_h1
CH18_h1
CH19_h1
CH20_h1
KZ09_h1
KZ10_h1
KZ11_h1
KZ12_h1
KZ13_h1
SMAE09_h1
KBAE01_h1
VAE05_h1
BAE13_h1
DQ472329_Kotlik_West
DQ472323_Kotlik_West
BAE08_h1
BAE11_h1
SMAE12_h1
DQ472280_Kotlik_West
DQ472335_Kotlik_West
NAE03_h1
SMAE18_h1
SAE10_h1
VAE02_h1
VAE07_h1
AF159401_DE_Western
CAE06_h1
CAE12_h1
MAE04_h1
HAE04_h1
VAE03_h1
VAE08_h1
VAE09_h1
SAE06_h1
SMAE10_h1
MAE02_h1
MAE03_h1
MAE01_h1
HAE03_h1
HAE02_h1
AJ867978_DE_Western
CAE11_h1
CAE05_h1
CAE07_h1
CAE08_h1
CAE09_h1
CAE10_h1
CAE13_h1
CAE14_h1
NAE01_h1
CAE17_h1
Pi28_h1
SMAE15_h1
AB072224_outgroup_Cl.rutilus
AY185800_SWE_Ural
AF429794_RU_Ural
Pi25_h1
Pi31_h1
Pi26_h1
Pi37_h1
Pi23_h1
Pi36_h1
Pa13_h1
Pa08_h1
Pi21_h1
Pa06_h1
Pa07_h1
Pa09_h1
Pa45_h1
Pa49_h1
Pa55_h1
Pa67_h1
Pa79_h1
Pa80II_h1
0.01
